# Suppressing retinal ganglion cell hyperactivity improves rod-driven signal fidelity during photoreceptor degeneration

**DOI:** 10.64898/2026.11.29.770025

**Authors:** Lee Sturgis, Micah Feri, Marianna Mathison, Frans Vinberg

## Abstract

Spontaneous hyperactivity of retinal ganglion cells (RGCs) is generally thought of as a pathological outcome of photoreceptor loss that results in an increase in background noise and therefore corrupts the retinal output signals on which many novel therapies (gene, cell, prosthetic and optogenetic) are predicated. This view is based almost entirely on data from fast-degenerating models recorded once rod loss is complete and thus describes cone-driven signaling at late-stage disease. We have now recorded rod-driven RGC responses during slow degeneration in P23H rhodopsin knock-in mice crossed onto a *Gnat2^−/−^* background in which the cones are structurally intact but do not generate any light responses. Hyperactivity develops progressively from 1 to 12 months, is correlated with the thinning of the outer nuclear layer and occurs earlier in females than in males. The mechanisms that contribute the most to hyperactivity are stage- and cell-type-dependent: retinoic acid signaling is the dominant contributor during the active phase of degeneration, whereas loss of tonic glutamate release from the photoreceptors becomes the principal driver of ON RGC firing later in the disease. Surprisingly, hyperactivity is accompanied by an increase in light-evoked gain so that rod-driven RGC signal fidelity is in fact preserved through 6 months. Low-dose application of a group III glutamate receptor agonist in P23H mice improves the signal-to-noise ratio of RGC responses beyond that seen in wild-type mice. Hyperactivity is therefore not uniformly corruptive, and any intervention to counter it will need to be matched to disease stage, cell type, and sex.

## Introduction

When a neural circuit loses its sensory input, the deafferented neurons downstream can become spontaneously hyperactive, a phenomenon reported across the auditory, somatosensory, and visual systems^1–3^. In inherited retinal degenerations such as retinitis pigmentosa (RP), which affects about 1 in 4,000 people worldwide^4^, photoreceptors die over years to decades, and retinal ganglion cells (RGCs), the retina’s only output neurons, exhibit increased glutamatergic drive and aberrant spontaneous activity in animal models and in patients^5–10^. This hyperactivity is widely considered as pathological noise: it lowers the signal-to-noise ratio (SNR) of surviving light responses^11^, may underlie the photopsias most patients report^12^, and is thought to corrupt the output channel on which gene therapy, cell replacement, prostheses, and optogenetics all depend^13–16^. Accordingly, suppressing it has been proposed as a strategy to protect what remains of visual signaling. The evidence for this view comes almost entirely from rd1 and rd10 mice, in which most rods die within the first postnatal month^17,18^. Degeneration therefore overlaps with retinal development, and recordings are necessarily made once rod loss is essentially complete. These studies characterize an endpoint in the retina that degenerates faster than in many patients, and they do not address the extended window in which treatment is still feasible^19^. When hyperactivity begins during slow degeneration, and whether the same drivers operate throughout, are poorly understood.

Since rods are lost first in these models, functional recordings from RGCs measure cone-driven signaling in a retina that has already lost most of its rod input. The output of the rod pathway itself has therefore not been characterized across degeneration, even though rods supply the overwhelming majority of photoreceptor input^20^ and sustain cone viability^21^. This is a critical gap in our knowledge because the rod pathway is where homeostatic compensation has been demonstrated most clearly, as synaptic scaling at the rod–bipolar synapse stabilizes transmission after partial rod loss^22–24^. If this compensation is reflected at the level of RGCs, it could also contribute to improved signal gain and fidelity of retinal output signals.

Three further questions remain open. First, the mechanisms are unresolved: loss of tonic photoreceptor glutamate, which depolarizes ON bipolar cells and their downstream targets^25^, and retinoic acid (RA) signaling, which drives hyperactivity in rd1 and rd10 mice^26,27^, have each been tested only at advanced stages, leaving their relative timing and cellular targets poorly defined. Second, the affected cell types are disputed, with reports implicating ON and OFF RGCs equally^5^, OFF RGCs alone^7^, or OFF-sustained cells predominantly^6^. Third, although photoreceptor degeneration is faster in female mice, an effect attributed to estradiol^28,29^, whether sex shapes inner retinal dysfunction has not been examined. Addressing each of these questions will directly inform in which patient population targeting hyperactivity could be successful.

We addressed these questions in *Rho^P23H/WT^* knock-in mice, which carry the most common autosomal dominant RP mutation in the United States^30^ and lose rods gradually over months^31^, crossed onto a *Gnat2*^−/−^ background in which cones are structurally intact and do not degenerate but are not light-responsive^32^. Every RGC response we record is therefore rod-driven, at every disease stage, a measurement that is not achievable in models in which rods are lost before cones. Using multielectrode array recordings from 1–12–month–old males and females, together with pharmacological manipulation of glutamatergic and RA signaling, we find that hyperactivity begins earlier in females, affects both ON and OFF RGCs, and is driven by mechanisms whose contributions change during disease progression. Importantly, the onset of hyperactivity is accompanied by an increase in light-evoked gain. Suppressing the circuit-driven component of hyperactivity raises the SNR of rod-driven responses in some cases to levels that exceed those measured from wild-type retinas. Therefore, hyperactivity is not uniformly corruptive, and interventions directed at it must be matched to disease stage, cell type, and sex.

## Methods

### Mice

*Rho^P23H/P23H^* knock-in mice^31^ and C57Bl/6J mice (Jax # 000644) were obtained from The Jackson Laboratory and crossed to generate *Rho^P23H/WT^* heterozygotes. *Rho^P23H/WT^* heterozygotes were subsequently crossed with *Gnat2* knockout mice^32^ obtained as a gift from Dr. Marie Burns (UC Davis) to produce the *P23H;Gnat^−/−^* mutant. Mice were aged to 1, 3, 6, and 12 months. All animals were housed in a humidity- and temperature-controlled environment with ad libitum access to food and water and on a 12 h light/dark cycle. All experiments were approved by the Office of Animal Care and Compliance at the University of Utah and conducted according to the ARVO Statement for the Use of Animals in Ophthalmic and Vision Research.

### Immunohistochemistry

Animals were sacrificed and eyes were promptly enucleated into room-temperature Ames’ media bubbling with 95% O_2_, 5% CO_2_. Corneas and lenses were removed. Eyecups were fixed in 4% paraformaldehyde (PFA) at 4°C for 30 minutes, rinsed in phosphate-buffered saline (PBS), then placed in sucrose gradients (10%, 20%, 30%) until the tissue sank. Eyecups were then incubated overnight in 20% sucrose/Optimal Cutting Temperature compound (OCT; Sakura Finetek) mix, then embedded in OCT, frozen on dry ice, and stored at −80°C. Tissue was cryo-sectioned at 10 μm and rinsed 3 x 5 min each in PBS to remove OCT. Nuclei were stained and coverslips were mounted with DAPI Fluoromount-G (Southern Biotech Cat. No.: 0100-20). Images adjacent to the optic nerve head were acquired at 20x magnification with a Leica Stellaris 8 confocal microscope. Outer nuclear layer thickness was measured using ImageJ.

### Multielectrode array recordings

RGC activity was recorded using a multielectrode array (MEA). Before recording, mice were dark-adapted for at least two hours. Animals were sacrificed and eyes were promptly enucleated into room-temperature Ames’ media bubbling with 95% O_2_, 5% CO_2_. Retinas were dissected and mounted ganglion cell side up on MCE gridded filter paper with a 1.5-2 mm hole, centered on the optic nerve head. The retinas were then mounted ganglion cell side down on either a 60-3DMEA200/12/40/iR-Ti-gr chip or planar 60MEA200/30iR-Ti-pr chip (Multi Channel Systems, GmbH), perfused with Ames’ media with 95% O_2_, 5% CO_2_ at 34°C, and allowed to acclimate for at least 1 h before recording. After the acclimation period, spontaneous recordings were performed in darkness as a series of 10 one-minute epochs, then light responses to a 1 s flash of light were recorded (1166.2 photons/μm^2^/s, 505 nm) at a sampling rate of 20 kHz. In experiments using DL-2-amino-4-phosphonobutyric acid (DL-AP4; Tocris Biosciences Cat. No.: #0101), retinas were perfused with 100 nM DL-AP4 for at least 20 minutes, and the recording protocol was repeated.

### Intravitreal injections

Mice were anesthetized with 10% ketamine and 5% xylazine via intraperitoneal injection. Eyes were dilated with atropine and swabbed with betadine. A small pilot hole was made with a 30-gauge needle anterior to the limbus, and 1 μL of 5 μM BMS 493^26,33^ (Tocris Biosciences Cat. No.: #3509) was injected. The contralateral eye received vehicle. The eye that received treatment or vehicle was alternated for each experiment, as was the order in which eyes were tested. Erythromycin was applied to the injection site, and mice were monitored for signs of infection. RGC activity was assessed via MEA after 4-6 days^26,27^.

### Data analysis

Data acquisition and conversion were performed with the Multi Channel Experimenter and DataManager, respectively. Plexon Offline Sorter was used for batch filtering and semi-automated spike sorting. Raw data was filtered with a 2nd-order 300 Hz Butterworth filter, and the spike detection threshold was −5 standard deviations from the mean. Statistical analysis and visualization were performed in MATLAB 2025a.

### Light response quantification

Cell type classification was performed using a bias index (BI)^34,35^: (R_ON_ – R_OFF_)/(|R_ON_| + |R_OFF_|), where R_ON_ and R_OFF_ are equal to the baseline-subtracted spike counts in the 300 ms window after light onset or offset. Cells where BI > 0.33 were classified as ON, BI < −0.33 as OFF, and −0.33 ≤ BI ≤ 0.33 as ON-OFF. Cells where |R_ON_| + |R_OFF_| < 0.5 were classified as non-responders and excluded. Signal-to-noise ratio (SNR) was calculated as (peak FR – baseline FR)/SD. Baseline spike counts, FR, and SD were determined in the 1 s dark period immediately preceding the light stimulus.

### Statistics and quantification

All tests were two-tailed, with α = 0.05. One biological replicate is one retina from one mouse, and the multiple single units (cells) recorded simultaneously within a retina are nested observations within that biological replicate. For each unit, mean spontaneous firing rate was computed over the recording duration. Unit-level values were averaged within each animal, and unless stated otherwise summary data are presented as mean ± S.E.M. across animals, with individual animals shown as points, and *n* values are given in each figure legend. Spontaneous firing rate across ages within a genotype was compared by one-way ANOVA on per-animal means followed by Tukey–Kramer post-hoc tests. Longitudinal between-genotype comparisons were conducted separately for each age on per-animal means using multiple unpaired t-tests with a Holm-Bonferroni correction. Longitudinal between-sex comparisons were conducted separately for each age using per-animal means and unpaired t-tests. These P values are not corrected for multiple comparisons and are reported descriptively to illustrate the time course. For comparisons among three or more groups at a single age, and for spontaneous firing within functionally classified populations (ON, OFF, ON–OFF), unit-level data were analyzed with linear mixed-effects models with animal as a random intercept. Each group pair was compared in a separate model, with Holm–Bonferroni correction within each family of comparisons. For the cell-type analysis, the family was the set of between-group comparisons within one type. Drug effects were assessed within animals, where per-animal mean firing rates in baseline and drug conditions were compared by two-tailed paired t-tests, with recordings matched by animal. A difference was deemed significant if p < 0.05 and is denoted in figures as * = p < 0.05, ** = p < 0.01, *** = p < 0.001.

## Results

### Spontaneous activity of RGCs increases with degeneration in *Rho^P23H/WT^;Gnat2^−/−^* mice

RGC hyperactivity, observed in several rodent models of RP, has not been reported in *Rho^P23H/WT^;Gnat2^−/−^* mice (hereafter referred to as “P23H mice”). To test this, we recorded spontaneous activity of RGCs in 1- to 12-month-old P23H mice using *ex vivo* MEA (see **Methods**). We found that spontaneous RGC activity increases throughout disease progression in P23H mice, as measured in dark-adapted retinas (**Fig. 1a, b**). This phenotype mimics that seen in rd1 and rd10 mice^5,9^, as well as P23H transgenic rats^7^, indicating that degeneration-induced RGC hyperactivity is not entirely species- or mutation-dependent. Spontaneous activity remains relatively stable between 1 and 3 months, then increases between 3 and 6 months and finally stabilizes at a hyperactive level after 6 and until at least 12 months of age (**Fig. 1a, b, e**). Over this same time period, the outer nuclear layer (ONL) becomes noticeably thinner in P23H mice (**Fig. 1c**), and shows a negative correlation with RGC spontaneous firing rates (Pearson’s r = −0.93) (**Fig. 1d**). Despite photoreceptor loss already at 1 and 3 months^22,31^, RGC spontaneous firing in P23H mice exceeds that of *Gnat2^−/−^* mice (hereafter referred to as “control mice”) only after 3 months of age (**Fig. 1e**).

**Fig. 1.**
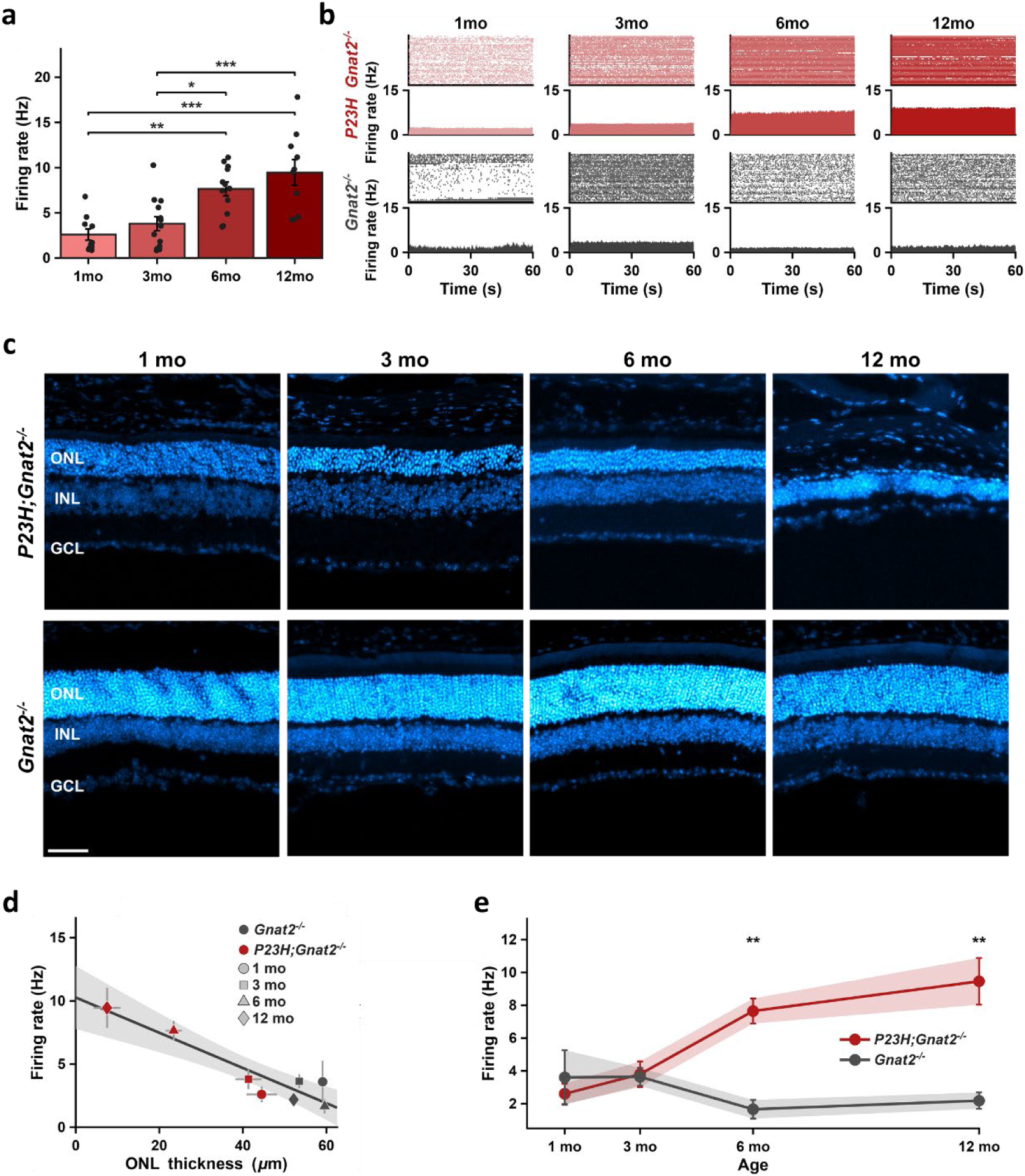
RGC firing rates increase and ONL thickness decreases in P23H mice over time. **a,** Bar graphs depicting mean RGC spontaneous firing rate (±SEM) in 1-, 3-, 6-, and 12-month P23H mice. Increasing darkness in red hue indicates increasing age. Per-animal mean firing rates between P23H animals across ages were compared with one-way ANOVA followed by Tukey-Kramer post-hoc comparisons, n = 10, 13, 12, and 10 animals at 1-, 3-, 6-, and 12 months. Overall ANOVA: *F*(3, 41) = 11.5, *P* = 1.29 x 10^−5^. 1 versus 3 months: *P* = 0.79, 1 versus 6 months: *P* = 0.002, 1 versus 12 months: *P* = 7.08 x 10^−5^. 3 versus 6 months: *P* = 0.017, 3 versus 12 months: *P* = 4.8 x 10^−4^. 6 versus 12 months *P* = 0.52. **b,** Spontaneous spike rasters and firing-rate traces in darkness from 50 representative cells (red hues, top panel) and control (black, bottom panel). **c**, Representative images displaying thinning ONL in P23H retinas (top row) relative to controls (bottom row). Scale bar = 50 μm. **d,** Group averages of spontaneous firing rate plotted against ONL thickness in P23H and control mice at 1, 3, 6 and 12 months. (Pearson r = −0.93, P = 0.0008). **e,** Timeline of average spontaneous RGC firing rates in P23H versus control mice; points show the mean and shading shows ±S.E.M. Mean firing rates were compared at each age using unpaired t-tests with Holm correction across ages. Data are mean ± S.E.M. across animals; sample sizes for P23H are as in **a**, and n = 2, 3, 4 and 6 control animals at 1, 3, 6 and 12 months. 1 month: t(10) = −0.64, P = 1. 3 months: t(14) = 0.09, P = 1. 6 months: t(14) = 4.32, P = 0.003. 12 months: t(14) = 3.82, P = 0.006

### Sex- and cell-type-dependent changes of RGC activity in the P23H model of retinal degeneration

Although we did not observe statistically significant RGC hyperactivity in 3-month-old P23H mice compared to controls in a mixed-sex cohort, it is possible that changes in RGC activity were masked by sexual dimorphism. Indeed, there have been reports of more severe retinal degeneration in female mice in mouse models of RP, including the P23H mouse^28,29,36,37^, that initiates at 2 months. However, it is unknown if the development of RGC hyperactivity is sex-dependent. To answer this question, we stratified our spontaneous activity recordings by sex. Interestingly, we found that while spontaneous activity of RGCs in females was significantly increased in 3-month-old P23H mice, RGCs in male P23H mice were surprisingly hypoactive at this age relative to female P23H mice and controls (**Fig. 2a, b**). These results demonstrate divergent changes in baseline activity of RGCs between males and females during slowly progressing retinal degeneration.

**Fig. 2.**
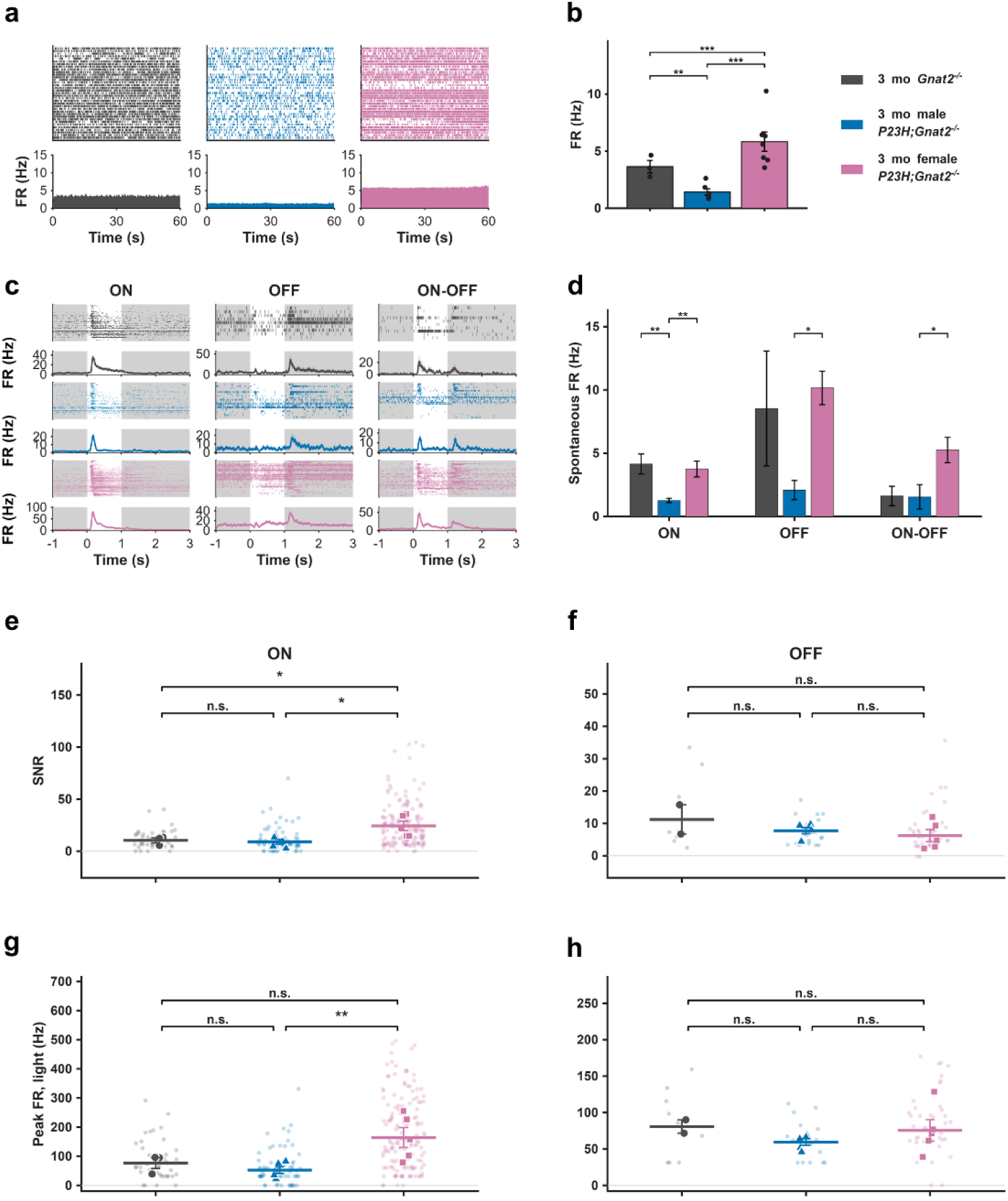
Emergence of sex- and cell-type-dependent RGC hyperactivity and changes in signal fidelity in 3-month P23H mice. **a,** Representative spontaneous spike rasters and firing-rate traces in darkness across 3-month-old control (left, gray), male P23H (middle, blue) and female P23H (right, pink) mice. **b,** Bar graph depicting mean (±S.E.M.) firing rates of control, male and female P23H RGCs. n = 3 control, 6 male and 7 female P23H mice (91, 159 and 322 units, respectively). Two-tailed pairwise linear mixed-effects models were fit on unit-level firing rates with animal as a random intercept, Holm–Bonferroni-corrected across the three comparisons. Male P23H vs control: *t*(248) = −2.91, *P* = 0.004. Female P23H vs control: *t*(411) = 3.74, *P* = 4.2 × 10⁻⁴. Female vs male P23H: *t*(479) = 7.09, *P* = 1.4 × 10⁻¹¹. **c,** Light-evoked responses in ON, OFF and ON-OFF RGCs in control, male and female P23H mice. Top: rasters for all responsive units. Bottom: mean (±S.E.M.) firing rate across units. Gray shading represents darkness; unshaded areas represent the 1 s light step. **d,** Spontaneous firing rates of ON, OFF and ON-OFF RGCs; bars show mean ± S.E.M. Statistics performed as in b, Holm-corrected within each subtype. For ON RGCs, control vs male P23H: *t*(89) = −3.16, *P* = 0.004. Control vs female P23H: *t*(172) = 0.46, *P* = 0.65. Male vs female P23H: *t*(191) = 3.44, *P* = 0.002. For OFF RGCs, control vs male P23H: *t*(22) = −1.94, *P* = 0.13. Control vs female P23H: *t*(44) = 0.96, *P* = 0.34. Male vs female P23H: *t*(50) = 2.82, *P* = 0.02. For ON-OFF RGCs, control vs male P23H: *t*(26) = 0.04, *P* = 0.97. Control vs female P23H: *t*(50) = 2.15, *P* = 0.07. Male vs female P23H: *t*(58) = 2.62, *P* = 0.03. **e,** SNR of ON RGCs in control, male P23H and female P23H mice. Small dots are individual cells, large symbols are animal means, and bars are mean ± S.E.M. across animals. Statistics performed as in **d** with Satterthwaite degrees of freedom. Control vs male P23H: *t*(17.8) = −0.27, *P* = 0.79. Control vs female P23H: *t*(15.2) = 2.61, *P* = 0.04. Male vs female P23H: *t*(14.2) = 3.42, *P* = 0.01. **f,** SNR of OFF RGCs in control, male P23H and female P23H mice. Control vs male P23H: *t*(66) = −1.86, *P* = 0.18. Control vs female P23H*: t*(66) = −1.91*, P* = 0.18. Male vs female P23H: *t*(66) = 0.18, *P* = 0.86. **g,** Peak light-evoked firing rate of ON RGCs in control, male P23H and female P23H mice. Control vs male P23H: *t*(16.0) = −0.73, *P* = 0.48. Control vs female P23H*: t*(14.5) = 2.42, *P* = 0.058. Male vs female P23H: *t*(13.8) = 3.73, *P* = 0.007. **h,** Peak firing rate of OFF RGCs in response to light offset in control, male P23H and female P23H mice. Control vs male P23H: *t*(18.3) = −1.09, *P* = 0.58. Control vs female P23H: *t*(15.1) = 0.08, *P* = 0.94. Male vs female P23H*: t*(15.0) = 1.57, *P* = 0.41.

Additionally, RGCs are divided into multiple subtypes^38,39^, and it is unclear precisely how the spontaneous activity of each subtype changes in degeneration. Here, we investigated the hyperactivity levels of the three major types (ON, OFF, and ON-OFF) in degeneration in male and female P23H mice. To determine the RGC subtype, retinas were photo-stimulated after spontaneous recordings, and responses were classified as ON, OFF, or ON-OFF and retrospectively matched with their putative source neuron from spontaneous recordings. Interestingly, ON RGCs in 3-month-old male P23H mice were significantly less active compared to age-matched controls (**Fig. 2c, d**). On the other hand, all RGC types in female P23H mice were more active than in males. However, activity of individual RGC subtypes in 3-month-old P23H female mice was not statistically different from that of controls (**Fig. 2d**), despite showing higher cumulative spontaneous activity (**Fig. 2b**).

RGC hyperactivity is understood to decrease the SNR in cone-mediated vision in retinal degeneration^11^. The increase in baseline RGC firing reduces the resolution of visual input. However, changes in rod-mediated signal fidelity of RGCs in degeneration are not fully understood. Therefore, we calculated the SNR and maximum firing rate (FR) in response to light onset for ON and light offset for OFF RGCs, comparing controls, male P23H, and female P23H at 3 months. Interestingly, the SNR in ON RGCs was higher in P23H females than in P23H males and controls. There was no significant difference in SNR in OFF RGCs between the three groups. Further, the maximum FR in female P23H ON RGCs increased relative to male P23H ON RGCs (**Fig 2. e, f**). No difference was observed in the maximum FR of OFF RGCs. These results suggest that spontaneous hyperactivity in RGCs may not be solely maladaptive, but rather part of a mechanism that increases signal gain to preserve light responses and connectivity in a deafferenting retina.

### Sex- and cell-type-dependent RGC hyperactivity evolves throughout disease progression

Many prior studies used more aggressive rd1 or rd10 models in which RGC hyperactivity is already present in young mice^5,9^. Our results above showed only subtle sex- and cell-type-specific changes in RGC activity at 3 months of age in the P23H model of RP. We next investigated how RGC hyperactivity develops in different cell types in males and females in 6-month-old P23H mice, where the overall activity of RGCs was significantly increased (**Fig. 1**). At this time point, both male and female P23H mice exhibit RGC hyperactivity compared to controls (**Fig. 3a, b**). Interestingly, whereas RGCs in 3-month-old P23H males were hypoactive, their hyperactivity levels surpassed those in females at 6 months (**Fig. 3b**). This increase was driven by ON RGCs, which were now significantly more active in males as compared to P23H females (**Fig. 3c, d**). Although ON RGCs in P23H female mice at this age were less active than those in males, they were still more active than those in controls (**Fig. 3d**). The SNR of ON RGCs was not different amongst 6-month controls, male P23H, and female P23H mice, nor was it different in OFF RGCs (**Fig. 3e, f**). However, the ON RGC peak FR was greater in male P23H retinas compared to controls and female P23H (**Fig. 3g**), while there is no significant difference in the peak FRs of OFF (**Fig. 3h**). Together, we see that RGC hyperactivity emerges earlier in females, however, specifically ON RGCs in P23H males become even more hyperactive than those in females by 6 months of age (**Fig. 3f**). Interestingly, while ON RGC light responses are mostly transient in 6-month-old control mice, both male and female P23H mouse retinas retain a significant sustained component (**Fig. 3c**). Potential mechanisms and dependence of SNR on light stimulus intensity will be speculated in the Discussion below. Ultimately, hyperactivity stabilizes and is indistinguishable between males and females in 12-month-old P23H mice, although the variance increased in both sexes (**Fig. 3i**). At this point, classification of RGC subtypes was no longer possible due to lack of reliable light responses.

**Fig. 3.**
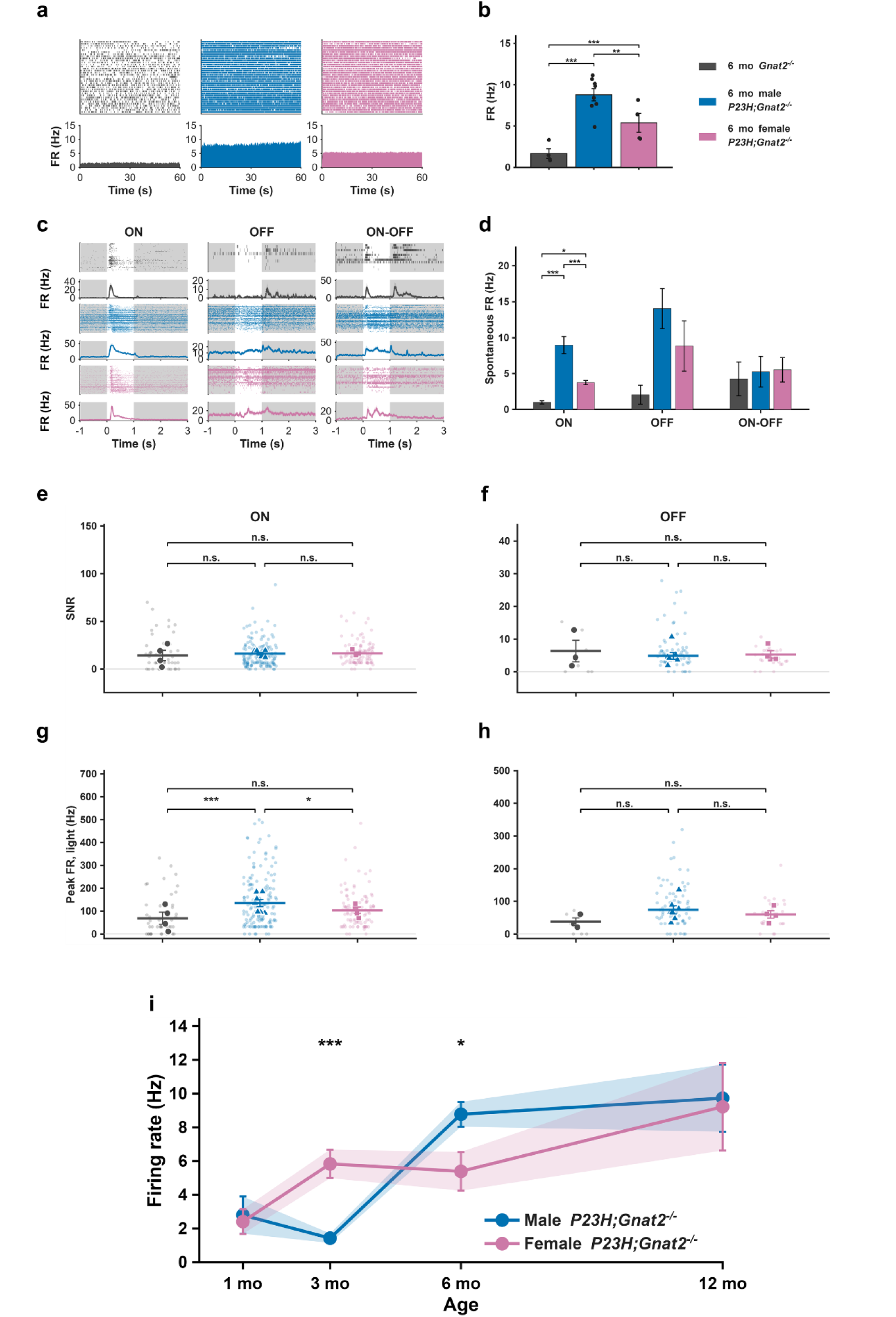
Sex- and cell-type-dependent RGC hyperactivity and changes in signal fidelity in 6-month P23H mice. **a,** Representative spontaneous spike rasters and firing-rate traces in darkness across 6-month-old control (left, gray), male P23H (middle, blue) and female P23H (right, pink) mice. **b,** Bar graph depicting mean (±S.E.M.) firing rates of control, male and female P23H RGCs. n = 4 control, 8 male P23H and 4 female P23H mice (64, 354 and 129 units, respectively). Two-tailed pairwise linear mixed-effects models were fit on unit-level firing rates with animal as a random intercept, Holm–Bonferroni-corrected across the three comparisons. Male P23H vs control: *t*(416) = 5.59, *P* = 1.3 × 10⁻⁷. Female P23H vs control: *t*(191) = 4.18, *P* = 8.9 × 10⁻⁵. Female vs male P23H: *t*(481) = −2.84, *P* = 0.005. **c,** Light-evoked responses in ON, OFF and ON-OFF RGCs in control, male and female P23H mice. Top: rasters for all responsive units. Bottom: mean (±S.E.M.) firing rate across units. Gray shading represents darkness; unshaded areas represent the 1 s light step. **d,** Spontaneous firing rates of ON, OFF and ON-OFF RGCs; bars show mean ± S.E.M. Statistics performed as in b, Holm-corrected within each subtype. ON RGCs, control vs male P23H: *t*(142) = 3.81, *P* = 6.2 × 10⁻⁴. Female P23H vs control: *t*(94) = 2.58, *P* = 0.011. Female vs male P23H: *t*(188) = −3.78, *P* = 6.2 × 10⁻⁴. OFF RGCs, control vs male P23H*: t*(62) = 2.31, P = 0.07. Control vs female P23H: *t*(29) = 2.27*, P* = 0.07. Male vs female P23H: *t*(79) = 0.33, *P* = 0.75. ON-OFF RGCs, control vs male P23H: *t*(54) = 2.01, *P* = 0.15. Control vs female P23H: *t*(28) = 1.28*, P* = 0.21. Male vs female P23H: *t*(64) = −1.71, P = 0.18. **e,** SNR of ON RGCs in control, male P23H and female P23H mice. Control vs male P23H: *t*(282) = −0.39, *P* = 1. Control vs female P23H: *t*(282) = 0.22, *P* = 1. Male vs female P23H: *t*(282) = 0.79, *P* = 1. **f,** SNR of OFF RGCs in control, male P23H and female P23H mice. Control vs male P23H: *t*(30.5) = 0.03, *P* = 1. Control vs female P23H: *t*(28.9) = −0.27, *P* = 1. Male vs female P23H: *t*(15.8) = −0.45, *P* = 1. **g,** Peak light-evoked firing rate of ON RGCs in control, male P23H and female P23H mice. Control vs male P23H: *t*(282) = 3.82, *P* = 5.0 × 10⁻⁴. Control vs female P23H: *t*(282) = 1.62, *P* = 0.11. Male vs female P23H: *t*(282) = −2.67, *P* = 0.016. **h,** Peak firing rate of OFF RGCs in response to light offset in control, male P23H and female P23H mice. Control vs male P23H: *t*(31.4) = 1.82, *P* = 0.24. Control vs female P23H: *t*(29.9) = 1.05, *P* = 0.61. Male vs female P23H: *t*(16.4) = −0.99, *P* = 0.61. **i,** Descriptive timeline of average spontaneous RGC firing rates in male versus female P23H mice; points show the mean of animal means and shading shows ±S.E.M. Male and female mice were compared at each age with unpaired t-tests on animal means. 1 month: *t*(8) = 0.29, *P* = 0.78. 3 months: *t(*11) = −4.61, *P* = 7.5 × 10⁻⁴. 6 months: *t*(10) = 2.57, *P* = 0.028. 12 months*: t*(7) = 0.15*, P* = 0.89.

### Spontaneous hyperactivity levels in overall RGC population vary by type

There has been a lack of clarity over which functional RGC type contributes most to hyperactivity^5–7^. To address this, we compared the spontaneous FRs of each major functional type in 6-month P23H retinas with those of pooled controls. We found that OFF RGCs are indeed more active than ON and ON-OFF RGCs in P23H animals (**Fig. 4a**). Since our spontaneous activity is measured in darkness, it is expected that OFF RGCs are more active in general. However, we also found that the baseline spontaneous activity of P23H OFF RGCs increased the most compared with controls (**Fig. 4b**), supporting previous observations^6^. This, however, does not explain how ON RGCs dictate the overall observed spontaneous firing rates (**Fig. 3**). Therefore, we calculated the proportion of functional types and found that 66% of recorded cells were ON RGCs, 10% were OFF RGCs, and 24% were ON-OFF RGCs in control animals (**Fig. 4c**). The same trend was evident in P23H mice, where ON RGCs made up 60% of the recorded cell population, OFF RGCs accounted for 24%, and ON-OFF RGCs accounted for 16% (**Fig. 4d**). Thus, OFF RGCs are the most hyperactive type, while ON RGCs comprise the majority of recorded cells in our experiments.

**Figure 4.**
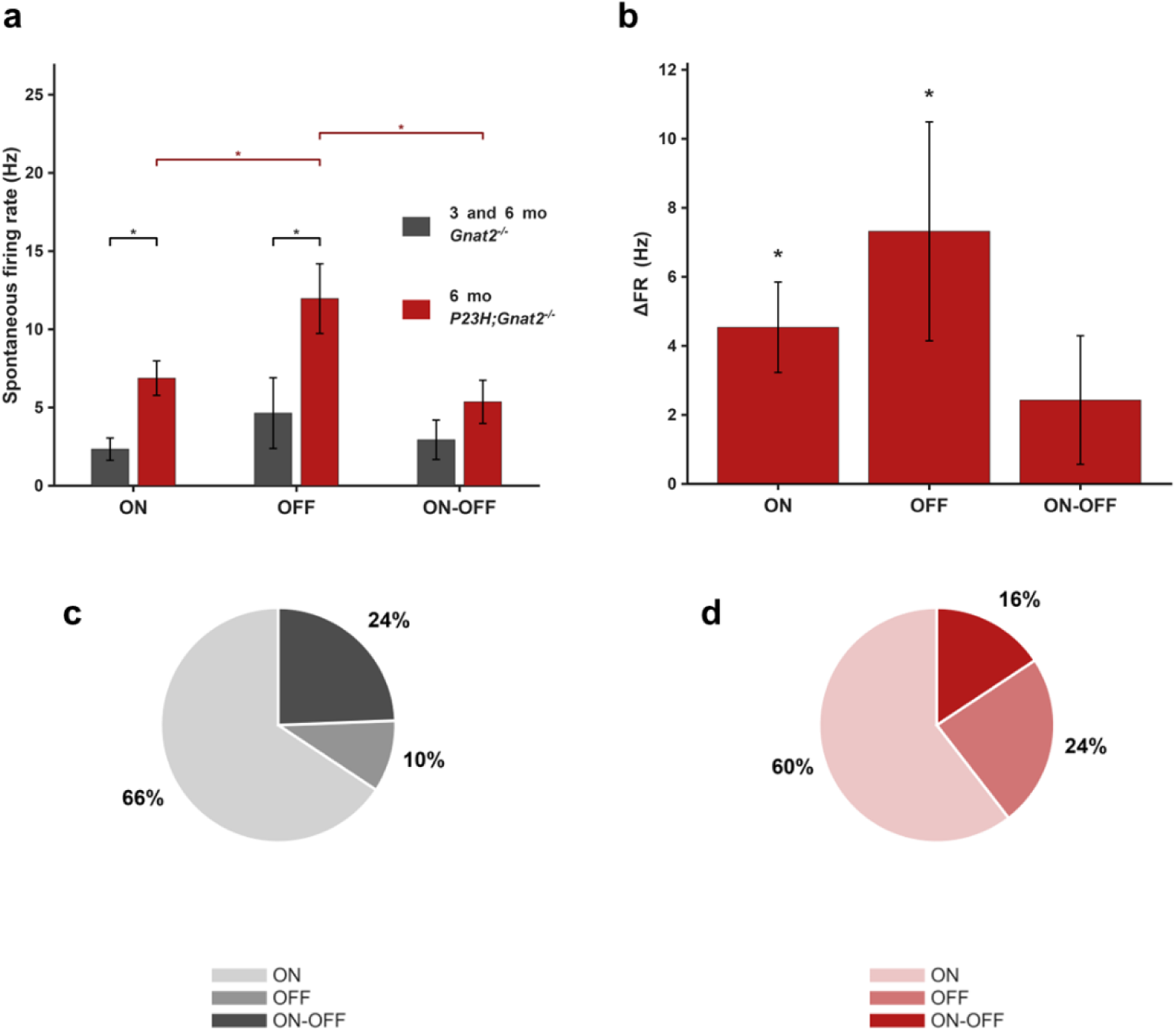
Spontaneous firing rate and proportion of functional cell types. **a,** Spontaneous firing rates of ON, OFF and ON-OFF RGCs in 6-month-old P23H mice (n = 10), compared with pooled control mice from 3 and 6 months (n = 7). Control vs P23H was tested within each subtype using a nested linear mixed-effects model (animal random intercept, Satterthwaite degrees of freedom), with Holm–Bonferroni correction across the three subtypes. Subtypes were compared within the P23H group using the same model with Holm–Bonferroni correction. Bars show mean ± S.E.M. across animals. ON RGCs, P23H vs control: t(37.1) = 2.39, P = 0.044. OFF RGCs, P23H vs control: t(100.6) = 2.81, P = 0.018. ON-OFF RGCs, P23H vs control: t(110.2) = 1.68, P = 0.096. Within P23H, ON vs OFF: t(24.0) = −2.88, P = 0.025. OFF vs ON-OFF: t(35.2) = 2.60, P = 0.027. ON vs ON-OFF: t(28.6) = 0.12, P = 0.91. **b**, Change in spontaneous firing rate (P23H minus control) of ON, OFF and ON-OFF RGCs. Stars indicate significance as in **a. c**, Proportion of ON, OFF and ON-OFF RGCs in control mice (66%, 10% and 24%). d, Proportion of ON, OFF and ON-OFF RGCs in P23H mice (60%, 24% and 16%).

### Reduced glutamate release contributes to RGC hyperactivity in 6-12-month-old P23H mice

Loss of rod photoreceptors in P23H retinas inherently decreases tonic glutamate release from photoreceptors to RBCs that express metabotropic glutamate receptor 6 (mGluR6). This relative decrease in glutamate release causes RBCs and ON RGCs to become partially depolarized at rest^25,40^. This could increase spontaneous activity of ON RGCs in darkness. To understand if decreased glutamate release resulting from lost rod photoreceptors drives spontaneous RGC hyperactivity, and if mGluR6 activation could be a potential treatment strategy, we supplemented retinas with a group III metabotropic glutamate receptor agonist, DL-2-amino-4-phosphonobutyric acid (DL-AP4) (100nM, a concentration shown to reduce baseline RGC noise without disrupting light responses^25^). In 3-month P23H females, DL-AP4 supplementation had no effect on overall spontaneous RGC activity (**Fig. 5a, b**), indicating that the earlier onset of RGC hyperactivity seen in female P23H mice is not primarily caused by decreased glutamate release. As degeneration progresses and more photoreceptors are lost, presumably less glutamate is released. Additionally, as disease progresses, degeneration and associated pathology outpaces outer retinal plasticity mechanisms, which are no longer able to maintain electrophysiological homeostasis^19,22,41^. Therefore, we examined the effect of DL-AP4 supplementation on 6-month P23H retinas. We found that 100nM DL-AP4 reduces RGC hyperactivity while preserving light responses (**Fig. 5c-f**). The overall FR reduction caused by DL-AP4 was attributed to a decrease in the spontaneous activity of ON RGCs (**Fig. 5f**) and improved their SNR (**Fig. 5g**). The peak FR of ON RGCs also increased (**Fig. 5i**). The SNR and peak FR of OFF RGCs were not affected (**Fig. 5h, j**). We also found that supplementing 12-month P23H retinas with DL-AP4 was sufficient to reduce spontaneous firing rates (Fig. 5i, m), though, due to the severity of degeneration at this time point, we were unable to determine changes in RGC functional types. Together, this provides evidence that decreased glutamate release as a result of fewer photoreceptors drives RGC hyperactivity in ON RGCs in 6-month P23H mice, and overall RGC firing in 12-month P23H mice, and suggests that supplementing lost glutamate to activate mGluR6 in ON bipolar cells is a potential therapeutic strategy to improve SNR in mid-late-stage degeneration.

**Figure 5.**
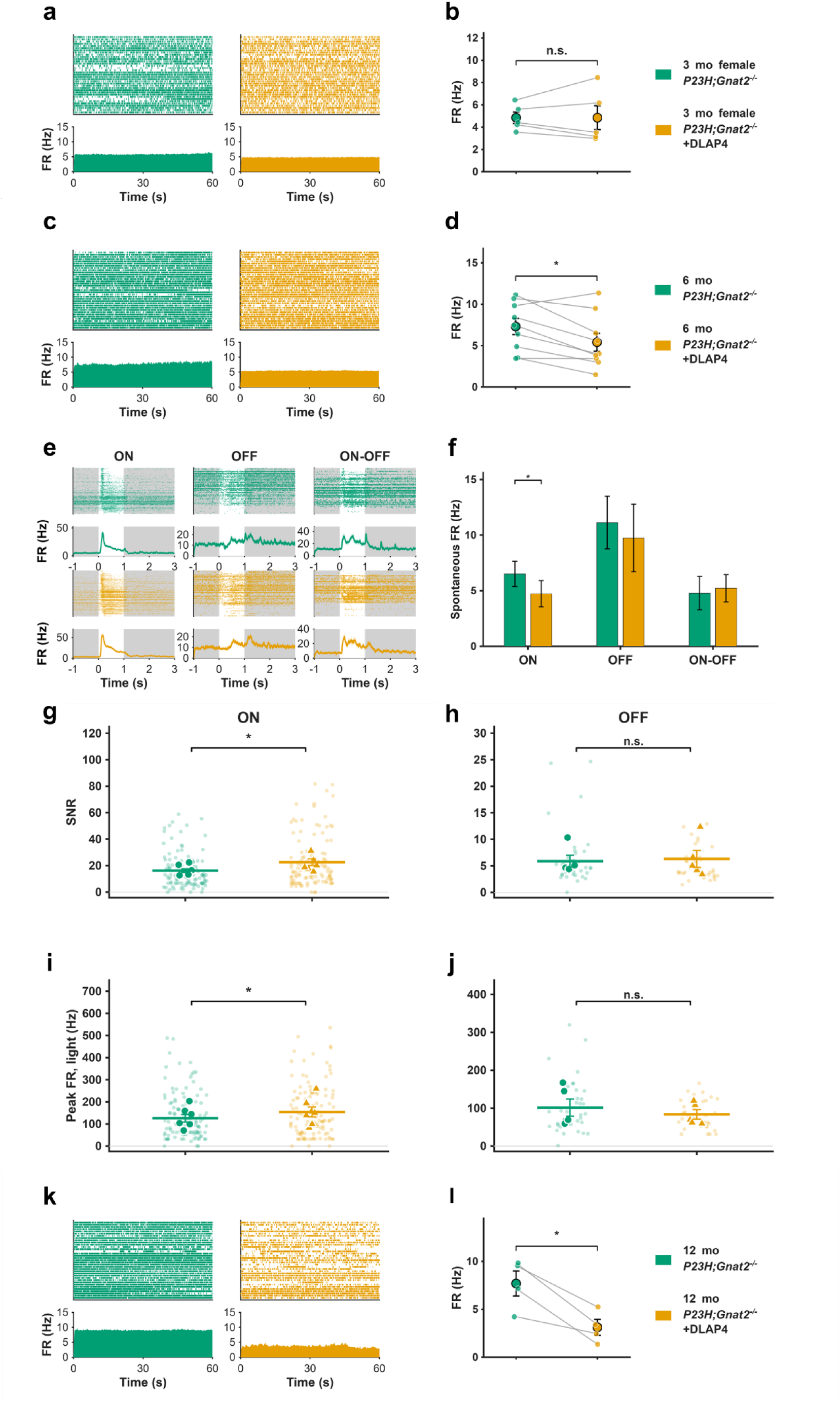
Glutamate agonist supplementation reduces RGC hyperactivity in mid-late-stage degeneration. Representative spontaneous spike rasters and firing-rate traces in darkness from **a** 3-month-old female P23H retinas (n = 5), **c** 6-month-old P23H retinas of both sexes (n = 9) and **k** 12-month-old P23H retinas (n = 4), before (green) and after (orange) 100 nM DL-AP4 supplementation. **b, d, l,** Mean (±S.E.M.) spontaneous firing rates before and after DL-AP4. Per-animal means were compared with two-sided paired t-tests. **b,** 3 months: *t*(4) = 0.01, P = 0.99. **d,** 6 months: *t*(8) = 3.08, *P* = 0.015. **l,** 12 months: *t*(3) = 4.41, *P* = 0.022. **e,** Light-evoked responses of ON, OFF and ON-OFF RGCs in 6-month-old P23H retinas before and after 100 nM DL-AP4. Top: rasters for all responsive units. Bottom: mean (±S.E.M.) firing rate across units. Gray shading represents darkness; unshaded areas represent the 1 s light step. **f,** Spontaneous firing rates of ON, OFF and ON-OFF RGCs (classified from baseline light responses) before and after DL-AP4 in 6-month-old P23H retinas (n = 9). Per-animal means were compared with two-sided paired t-tests, Holm–Bonferroni-corrected across subtypes. ON RGCs: *t*(8) = 3.89, *P* = 0.014. OFF RGCs*: t*(8) = 0.96, *P* = 0.73. ON-OFF RGCs: *t*(8) = −0.46, *P* = 0.73. **g,** SNR of ON RGCs in 6-month-old P23H retinas before and after 100 nM DL-AP4. Within-cell differences were compared using a linear mixed-effects model with animal as a random intercept and Satterthwaite degrees of freedom: *F*(1, 8.5) = 5.75, *P* = 0.042. **h,** SNR of OFF RGCs: *F*(1, 35) = 1.61, P = 0.21. **i,** Peak light-evoked firing rate of ON RGCs: *F*(1, 113) = 4.11, *P* = 0.045. **j,** Peak firing rate of OFF RGCs: *F*(1, 35) = 3.51, *P* = 0.069.

### Retinoic acid contributes to RGC hyperactivity in 3-6-month-old P23H mice

Retinoic acid (RA) levels are elevated in Müller glia in rd1 mice^42^, and underlie dendritic outgrowth in a model of light-induced retinal degeneration^43^. Additionally, there is direct causal evidence that RA drives RGC hyperactivity in photoreceptor degeneration^26,27^. However, the studies elucidating the role of RA in RGC hyperactivity utilized the fast-degenerating rd1 and rd10 models at time points where significant degeneration had already occurred^18^. Therefore, we sought to understand the role RA plays in RGC hyperactivity throughout the degeneration process. To achieve this, we intravitreally injected RA receptor inverse agonist, BMS 493, in the most hyperactive groups (3-month P23H female mice, 6-month P23H male mice, and 12-month P23H mice of both sexes) and compared spontaneous FRs to those of the contralateral eye that received vehicle injection. At 3 and 6 months, we observed a significant decrease in spontaneous firing rates of the BMS 493-injected eye compared to controls (**Fig. 6a-d**). At 12 months, the mean RGC FR after BMS 493 treatment surprisingly increased (**Fig. 6e, f**). These findings provide evidence that RA drives RGC hyperactivity in early- to mid-disease, supporting earlier studies^26,27^. Conversely, we find that RA may have a protective effect on RGC hyperactivity in late-stage degeneration. These results support inhibiting RA as a potential therapeutic strategy in early- to mid-stage retinal degeneration, but may exacerbate RGC hyperactivity in advanced degeneration.

**Figure 6.**
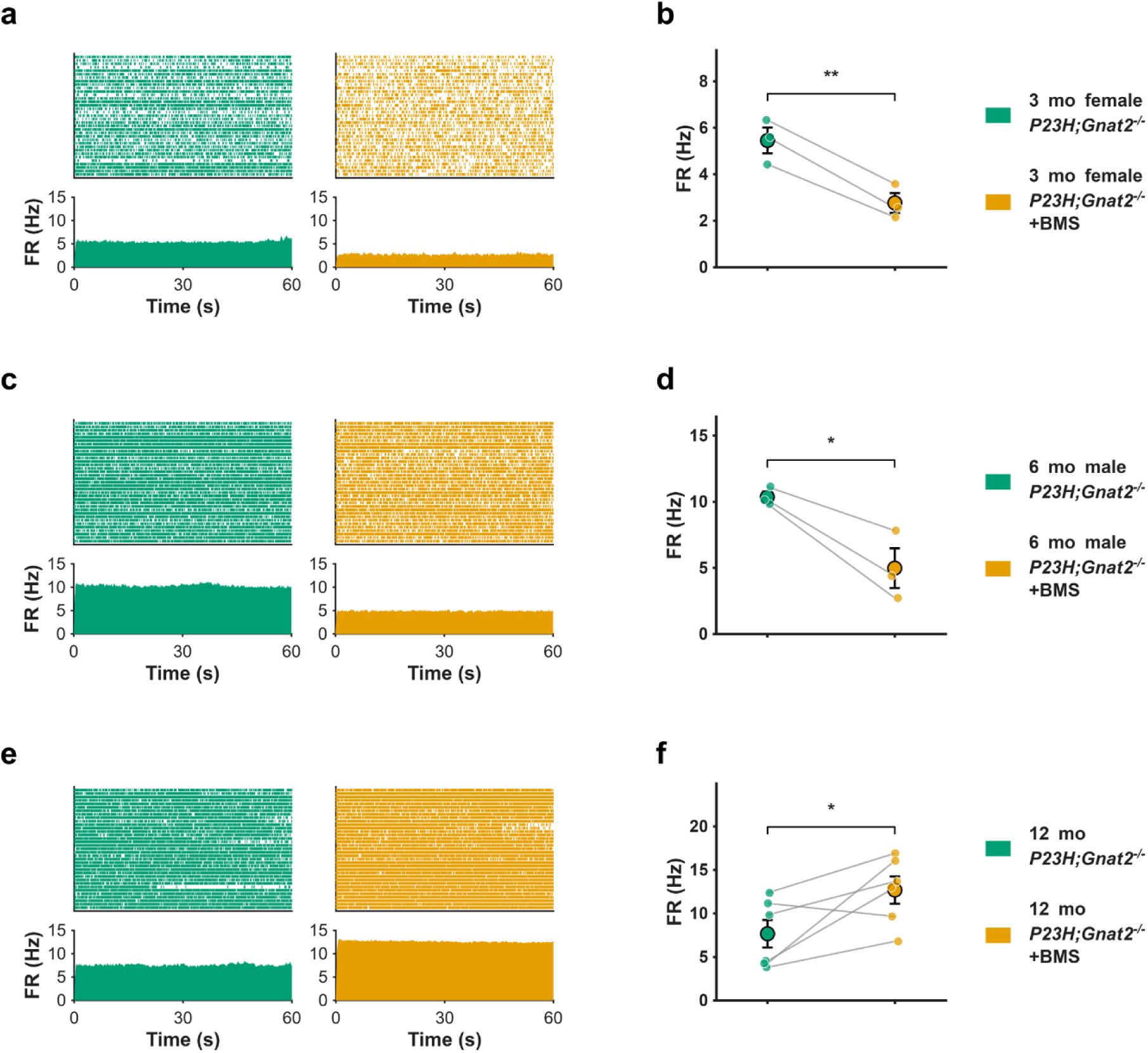
Retinoic acid receptor inhibition reduces RGC hyperactivity in early-mid-stage degeneration. **a, c, e,** Representative spike rasters (top) and firing-rate traces (bottom) of spontaneous activity in darkness from **a** 3-month-old female (n = 3), **c** 6-month-old male (n = 3) and **e** 12-month-old (n = 6) P23H mice, in the untreated eye (green, left) and the BMS 493-treated contralateral eye (orange, right) of the same animal. **b, d, f,** Mean spontaneous firing rates of untreated and BMS 493-treated eyes, compared with two-sided paired t-tests on per-animal means. **b,** 3 months: *t*(2) = 12.04, *P* = 0.007. **d,** 6 months: *t*(2) = 4.86, *P* = 0.040. **f,** 12 months: *t*(5) = −2.67, *P* = 0.045.

## Discussion

Here we tracked RGC output across the full course of slow, rod-driven photoreceptor degeneration and found that spontaneous hyperactivity is not a single, uniform phenotype. It emerges in a sex-dependent manner, affects both ON and OFF RGCs, and is driven by mechanistically distinct processes at different disease stages. Unexpectedly, the onset of hyperactivity is not accompanied by a loss of light-response fidelity, suggesting that increased baseline firing may initially occur simultaneously with increased light-induced firing rate, rather than simply corrupting rod-driven signal transmission. Together, these results argue that the timing, cellular target, and therapeutic strategy of interventions aimed at RGC hyperactivity must be stage- and sex-specific.

### Impact of hyperactivity on light response fidelity

Much of the plasticity observed in retinal degeneration is considered pathological. Negative plasticity includes RGC hyperactivity that reduces visual signal SNR, cellular reprogramming^10^, and rewiring events such as bipolar and horizontal cell dendrite retraction^18,44–47^. These negative changes have been observed in advanced disease, when the rod pathway is almost entirely deafferented. An argument can also be made for positive, or homeostatic plasticity in the degenerating retina, though evidence is limited in late-stage degeneration. After rods have degenerated, functional ectopic synapse formation between cones and deafferented RBCs occurs but is relatively rare^46,47^. In the *Cngb^neo/neo^* mouse model of RP that does not exhibit hyperactivity, cone-mediated RGC light responses remain stable during rod loss until advanced stages^48^. Instances of homeostatic plasticity have been described in the rod pathway earlier in degeneration, when at least some rods are still present, such as synaptic potentiation from rods to RBCs^22,23^, and increased RGC gain in 3-6-month-old P23H mice observed here (**Figs. 2** and **3**). Taken together, these results suggest that the rod pathway increases its gain to compensate for the reduced input from photoreceptor cells while degeneration occurs in an attempt to preserve retinal output. However, once the majority of photoreceptors are lost, the changes become more maladaptive and hamper vision restoration therapies^7,19,26,27^. Also, it is important to note that our experiments used simplified full-field stimulation and focused on the rod pathway, as cones were silenced by *Gnat2* deletion. Others have shown that temporal and spatial receptive fields, as well as inhibitory signaling, can change after photoreceptor loss^7,24,49^. It is possible that the apparent increase in rod pathway gain in P23H mice comes at the expense of temporal and spatial resolution, as well as compromised feature-detection properties across different RGC subtypes. We also did not assess the SNR in very dim light and cannot rule out compromised RGC responses and vision under such conditions.

### Dependence of hyperactivity on sex and stage of degeneration

Our data extend the observation that photoreceptor degeneration proceeds faster in female mice, an effect attributable to estradiol^28^, into the inner retina. RGCs in female P23H mice become hyperactive at 3 months, whereas RGCs in males do not diverge from controls until 6 months. The timing is consistent with the sexually dimorphic course of outer-retinal decline: ERG a- and b-wave amplitudes separate by sex at 2 months and diverge further by 3 months in this model^28,29^, the same window in which estradiol production becomes fully established and mice reach maturity, roughly equivalent to a 20–30-year-old human^50^. By 6 months, male P23H mice have passed through the young-adult to middle-age transition^50^ and are plausibly at a stage of degeneration comparable to that of 3-month-old females. Supporting this, ONL thickness is equivalent in 7-month-old P23H females and 10-month-old males, as well as between ovariectomized female P23H mice and P23H males at 7 months^28^. That both sexes show a period of rapid acceleration followed by a plateau, converging by 12 months, indicates that the onset of hyperactivity tracks the stage of photoreceptor loss rather than sex per se (see **Fig. 1c, d**). Therefore, sex appears to determine the rate of degeneration rather than the mechanism of hyperactivity. This conclusion has practical consequences for the design of preclinical studies, which commonly pool sexes at a fixed age and would, at 3 months in this model, average a hyperactive and a hypoactive population into an apparently normal one.

It is interesting that hyperactivity does not increase much after 6 months of age despite substantial degeneration between 6- and 12-month-old mice (**Fig. 1c, e**). On the other hand, RGCs remain highly spontaneously active in 12-month P23H mice. Perhaps RGCs reach a limit on the level of activity that can be metabolically supported but continue to fire action potentials despite complete loss of light-induced input. Although others have suggested that this hyperactivity could prevent successful vision restoration therapies, our results indicate that it may not meaningfully affect the SNR if light input can be restored. This hypothesis is consistent with recent clinical successes, including subretinal implants^14^, optogenetics^15^, or gene therapies^13^. Moreover, continuous RGC firing may serve a trophic role, maintaining the optic nerve and retinorecipient central targets in a state that remains responsive to input^51^, a prerequisite for any therapy intended to restore vision after decades of blindness.

### Cell-type specificity of hyperactivity

Whether hyperactivity is carried by ON or OFF RGCs has been contested, with reports implicating OFF RGCs alone^6,7^ or both populations equally^5,9^. We find that both contribute, but in different ways. OFF RGCs reach the highest absolute firing rates and have the greatest increase relative to controls, whereas ON RGCs, which comprise roughly two-thirds of the recorded population, dominate the aggregate output. More informative than either observation is that the two populations respond differently to mechanistic perturbation. Blocking group III mGluR signaling preferentially reduced ON RGC firing, consistent with the loss of tonic photoreceptor glutamate acting through the sign-inverting rod-bipolar pathway, whereas RA receptor inhibition reduced firing more broadly. Hyperactivity seen in the OFF pathway may arise more from cell-intrinsic changes such as increased hyperpolarization-activated cyclic nucleotide-gated (HCN) channels, leading to increased hyperpolarization current density, as well as the purinergic P2X7 receptor^26,52,53^. Supporting the idea that multiple mechanisms contribute differently to hyperactivity in ON and OFF cells, ON RGC spontaneous activity depends on synaptic input, while OFF RGC spontaneous activity does not in wild-type mice^54^. Thus, cell-type identity may predict which upstream driver dominates, and could partly explain why studies sampling different RGC populations at different stages have reached conflicting conclusions. We acknowledge that collapsing more than forty functional RGC types^38,39^ into three response classes cannot capture the full heterogeneity of the response, particularly given evidence that ON center receptive fields narrow, and OFF surround receptive fields widen during degeneration^7,49^ and after photoreceptor ablation^55^.

### Mechanisms of RGC hyperactivity

Several lines of evidence indicate that the hyperactivity we observe originates upstream of RGCs rather than from changes in their own membrane properties. RGC intrinsic excitability and electrophysiological properties are largely unchanged after photoreceptor death^6,7,24,56^, RGCs retain relatively stable morphology^57^, and persist until very late disease stages^57,58^. Local field potential (LFP) oscillations can contribute to RGC spontaneous bursting activity in advanced degeneration and have a distinct, rhythmic, low-frequency signature. This bursting activity originates in bipolar and amacrine cells, is unmasked in late stages of photoreceptor loss, and is transmitted to RGCs^59–65^, and highlights how changes in upstream physiology can propagate through the retinal circuitry and modulate retinal output. Our pharmacological investigations support the notion that hyperactivity originates upstream of RGCs, as restoring glutamatergic drive with DL-AP4 suppressed spontaneous firing selectively in ON RGCs, the population whose resting potential depends on tonic mGluR6 activation upstream. An alternative explanation, loss of inhibitory input, is less well supported, as blocking inhibition can modulate but has not consistently reproduced or occluded the hyperactive phenotype in previous work^11,24,65^. RGC hyperactivity has been regarded as a pathological consequence of deafferentation that degrades visual signals by raising background noise^11^, and its suppression has accordingly been proposed as a strategy to improve signal fidelity^26,63,66,67^. Our measurements complicate this view. At the onset of hyperactivity, the SNR of rod-driven light responses was enhanced rather than degraded, and peak light-evoked firing rates were maintained or elevated. This is indicative of a compensatory gain increase that scales signal and noise together, and it parallels homeostatic adjustments documented elsewhere in the rod pathway, such as synaptic scaling at the rod–RBC synapse that stabilizes bipolar cell output in 1-month P23H mice when the rod response is halved, though this compensation fails by 3 months^22,23^. Previous work in an acute ablation model found rod-driven RGC output was reduced by only 22% after 50–60% rod loss^24^, while cone-driven output was potentiated. Because cones do not respond to light in our model, the increased output we observe is attributable to the rod pathway. Thus, our results indicate that rod-driven retinal output can be upregulated during naturally occurring degeneration. A compensatory interpretation also resolves the otherwise puzzling result that DL-AP4 had no effect in 3-month female P23H retinas, as expected if gain upstream of the RGCs is still adequate at that point to maintain glutamatergic drive, with hyperactivity arising from a different source. We emphasize that preserved SNR is evidence that early hyperactivity is not purely corruptive; however, it is not proof of a functional benefit. Establishing that will require localizing the change in gain within the circuit and directly measuring information transmission and visually guided behavior across a broad range of ambient light conditions. It is possible that the sensitivity of RGCs in very dim light is compromised despite the preserved SNR at the fixed mesopic stimulus used in this study.

By mid-to-late disease, the balance shifts. DL-AP4 suppressed spontaneous ON RGC firing in 6- and 12-month-old P23H retinas while light responses persisted at 6 months, indicating that progressive loss of photoreceptor glutamate becomes a dominant driver once outer-retinal homeostatic mechanisms are exhausted^41^. However, signal gain in ON RGCs remains amplified at this time point, maintaining but not improving signal fidelity, suggesting that a compensatory mechanism analogous to that seen in the outer retina is present but is weakening in the bipolar–amacrine–RGC circuit. This transition is consistent with the broader trajectory of the degenerating retina, in which aberrant dendritic growth and retraction, ectopic synaptogenesis and ion channel remodeling accumulate^10,44–47,53,58^, and bipolar cell output ultimately declines^10,68^. Although disease-modifying treatment is of limited value at these stages^19^, glutamatergic supplementation is not intended to rescue photoreceptors but to restore the SNR of whatever light-driven input remains^11^, and may therefore retain value as an adjunct to vision-restoration approaches that depend on inner-retinal signaling.

RA signaling follows the opposite trajectory. Elevated RA is seen in late-stage rd1 mice and after light-induced degeneration^42,43^, and is necessary for RGC hyperactivity in rd1 and rd10 mice^26,27^. However, these studies examined RGC activity at advanced stages following rapid degeneration^18^. We find that RA receptor inhibition reduces spontaneous firing at 3 and 6 months but increases RGC firing at 12 months, indicating that RA contributes while degeneration is actively progressing and ceases to be a principal driver once most photoreceptor loss is complete. The extent to which RA signaling becomes counterproductive late in disease will require a dedicated, adequately powered experiment. Caution is warranted in any case, as RA receptors are expressed across many retinal cell types^69^ with wide-ranging direct and indirect consequences^70^. RA lies upstream of numerous structural and functional changes in degeneration beyond hyperactivity^42,43,68^, and there is evidence that RA protects cones in the very late-stage rd1 retina^42^.

It is also possible that changes in circuit inputs drive cell-intrinsic alterations in RGC physiology that vary by cell type and upstream pathways. Activity blockade in hippocampal neurons induces RA upregulation and postsynaptic scaling^71^ and an analogous mechanism could drive OFF RGC hyperactivity, while elevated glutamatergic signaling modulates NMDAR subunit composition in ON RGCs in rd10 mice^72^. Our analyses provide evidence for multiple driving factors but show that each contributor depends largely on sex, disease timing, and cell type, highlighting the complexity of the retinal circuit and the importance of investigating degeneration in different contexts.

## Data Availability Statement

The multielectrode-array and outer nuclear layer (ONL) thickness data generated in this study have been deposited in the Dryad Digital Repository under accession code https://doi.org/10.5061/dryad.fttdz0990. The deposit includes the values plotted in every panel of Figures 1–6 and the statistics reported in the figure legends. The dataset will be made publicly available upon publication.

## Acknowledgments

We thank Zia L’Ecuyer Morison and Deepa Mathew for constructive feedback and help in the laboratory.

## Author contributions

Lee Sturgis: Writing -original draft, Conceptualization, Investigation, Writing -review & editing, Methodology, Data Analysis, Data curation, Validation, Visualization.

Micah Feri: Investigation, Data Analysis, Writing -review & editing, Visualization.

Marianna Mathison: Investigation, Writing -review & editing.

Frans Vinberg: Writing -original draft, Conceptualization, Writing -review & editing, Methodology, Resources, Funding acquisition, Validation, Supervision, Project administration.

